# Genetic and structural analyses elucidate residues critical for the function of MraZ, a widely conserved bacterial transcriptional regulator

**DOI:** 10.64898/2026.12.07.772059

**Authors:** Kelly Resendes, Hiran Malinda, Maria L. Bjärterot-White, Kira Ruiz-Houston, Anya Wojtkowiak, Logan Suits, Abigail Hough-Neidig, Makenzie Davenport, Eric Lewandowski, Yu Chen, Prahathees J. Eswara

## Abstract

In nearly all bacteria, division and cell wall (*dcw*) gene cluster encodes for proteins involved in cell division and peptidoglycan synthesis. Thus, expression of *dcw* cluster genes serves as a pivotal checkpoint governing cell cycle progression. Across diverse bacterial phyla, the transcription factor responsible for this is MraZ. Intriguingly, *mraZ* is the first gene of the *dcw* cluster and its expression is subject to auto-regulation. Accordingly, increased accumulation of MraZ leads to decreased transcription of *dcw* genes in the Gram-positive model bacterium *Bacillus subtilis*. More specifically, we previously reported that overproduction of MraZ is lethal due to severe inhibition of cell division. Disrupting the DNA-binding ability of MraZ abolished the toxic phenotype. Although widely conserved, the mechanistic details of MraZ-DNA interaction remains unclear. MraZ is a non-canonical DNA binding protein similar to AbrB/SpoVT/MazE and lacks the helix-turn-helix motif commonly found in most transcription factors. Instead, MraZ forms an octamer or larger complexes and engages DNA using a cradle-like surface. However, it was recently proposed that to fully engage the MraZ binding region of DNA, the oligomeric complex must open up, yet the nature of factors favoring complex relaxation are undefined. To help address this important knowledge gap, we exploited the MraZ-dependent lethal phenotype in *B. subtilis* and isolated bypass mutants within *mraZ*. Unsurprisingly, one of the mutation mapped to the DNA-binding cradle of MraZ, but the specific influence of the remaining mutations were unclear. To clarify this, we solved the crystal structure of the *B. subtilis* MraZ octamer thereby providing the first experimentally determined structure of this protein from a Gram-positive organism. With the aid of this information, we infer that other bypass mutations negatively impact oligomerization. Furthermore, bioinformatics analysis revealed that the C-terminal amino acids of MraZ is unstructured in *B. subtilis* and other organisms. Therefore, using systematic truncation analysis, we demonstrate that this disordered region finetunes the function of the MraZ repressor. In sum, our data adds credence to the notion that MraZ oligomerization is a prerequisite for its repressor function and sheds light on the critical physiologically-relevant regulatory function of the unstructured C-terminal residues.

**Importance/Significance:** MraZ is a highly conserved transcriptional factor that functions as a key cell cycle regulator in bacteria. Specifically, it is responsible for timing the expression of genes involved in cell division and cell wall synthesis. Despite its fundamental role, our understanding of the MraZ-DNA interaction remains incomplete. A recent report established the importance of MraZ oligomerization in binding DNA. In this study, using genetics and structural biology approaches we deepen our understanding of MraZ; specifically, we uncover key residues that are critical for DNA binding and oligomerization. Collectively, our findings reveal multiple amino acids that are critical for the repressor function of MraZ. Thus, this study advances our overall mechanistic understanding of how this conserved transcription factor binds DNA and orchestrates cell cycle progression.

## Introduction

One of the key defining qualities of living organisms is their ability to reproduce. For single-celled organisms such as bacteria, cell division fundamentally leads to the generation of viable offsprings. As such, throughout evolution, genes that enable this vital process are conserved within the division and cell wall (*dcw*) cluster^1^. This genetic architecture allows cells to precisely govern cell cycle progression simply by exerting strict transcriptional control of a singular (*dcw*) locus. MraZ, the principal protein of interest in this study, fulfills this key regulatory role in diverse bacterial phyla^2–5^. *mraZ* is often the first gene of the *dcw* cluster^1,6^, and is retained even in bacteria with minimal genomes^4,7^. Given that MraZ typically functions as a transcriptional repressor^2,5^, its accumulation is subject to autoregulation (**Fig. 1A**).

**Figure 1.**
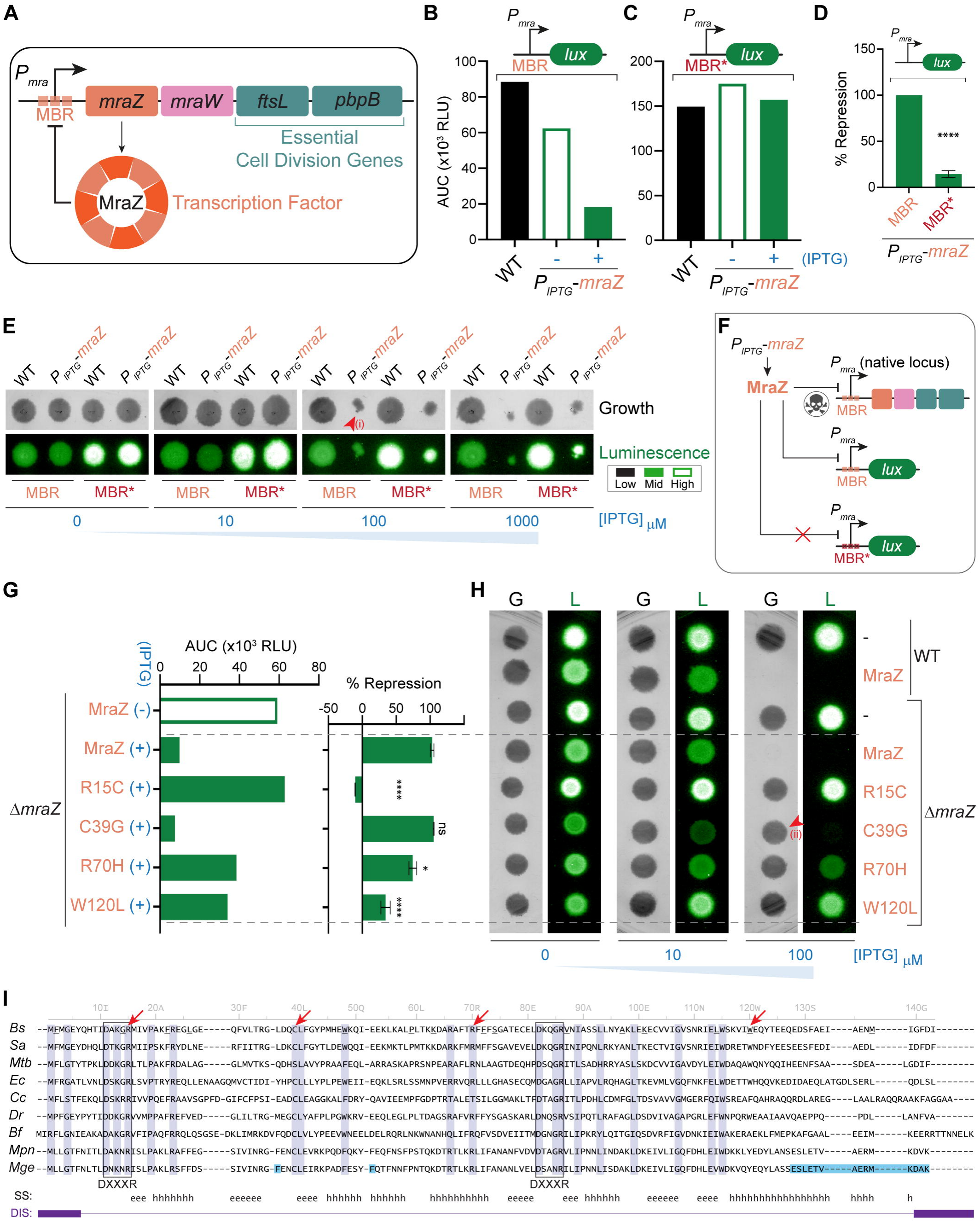
Suppressor screen reveals residues that are critical for the repressor function of MraZ. **(A)** Schematic of the *B. subtilis mra* operon, which includes *mraZ*, *mraW*, and the essential cell division genes *ftsL* and *pbpB*. MraZ binding repeats (MBR) upstream of *mraZ* is recognized by MraZ to repress the transcription of the *mra* operon. In this report, we show that *B. subtilis* MraZ forms an octamer. **(B-D)** *P_mra_-lux* reporter validation. Area under the curve (AUC) of relative luminescence units (RLU) over 3 h of growth for strains harboring wild type (WT) promoter with native MBR (B) or mutated MBR (MBR*; C). Black bars, reporter alone (WT; fKR73 in B, fKR75 in C). Open and filled bars, strains that also carry IPTG-inducible *mraZ* (fKR74 in B, fKR76 in C) grown without (-) or with (+) 1000 µM IPTG. Data representative of three independent experiments are shown. Percent repression normalized to the native MBR promoter is shown (D). The mean ± SD of three independent experiments is indicated. ****, *P* < 0.0001 by *t* test. **(E)** Colony formation on LB agar (Growth) and its corresponding luminescence (green) of WT and IPTG-inducible *mraZ* strains harboring either the MBR reporter (fKR73, WT; fKR74, *P_IPTG_-mraZ*) or MBR* reporter (fKR75, WT; fKR76, *P_IPTG_-mraZ*) grown without or with IPTG at indicated concentrations. Images are representative of 3 independent biological replicates. Arrowhead (i) indicates spontaneous suppressor formation. **(F)** Illustration showing that repression of the native *mra* operon is the source of toxicity in both MBR and MBR* reporter backgrounds. **(G)** *P_mra_-lux* promoter activity of suppressor mutants. Left panel: AUC of RLU over 3 h representative of three independent experiments. Right panel: Percent repression relative to MraZ control. The means ± SD normalized (n = 3) are shown. Significance is versus MraZ control by one-way ANOVA with Dunnett’s post hoc test: *, *P* < 0.05; ****, *P* < 0.0001; ns, not significant. Strains used: Δ*mraZ* strain complemented with *mraZ* (fKR217), R15C (SS44; fKR224), C39G (SS49; fKR225), R70H (SS10; fKR227), or W120L (SS39; fKR223). Conditions without (-) and with (+) 1000 µM IPTG are indicated. **(H)** Growth (G) and luminescence (L) of reporter strains in WT (fKR73, -; fKR74, MraZ) and Δ*mraZ* background (listed under G). The images shown are representative of three experiments. Arrowhead (ii) points to the colony of C39G mutant that exhibits severely diminished *P_mra_-lux* activity. **(I)** Multiple sequence alignment of MraZ homologs from *B. subtilis* (*Bs*; Firmicutes), *Staphylococcus aureus* (*Sa*; Firmicutes), *Mycobacterium tuberculosis* (*Mtb*; Actinobacteria), *E. coli* (*Ec*; Gammaproteobacteria), *Caulobacter crescentus* (*Cc*; Alphaproteobacteria), *Deinococcus radiodurans* (*Dr*; Deinococcus-Thermus), *Bacteroides fragilis* (*Bf*; Bacteroidetes), *M. pneumoniae* (*Mpn*; Mollicutes), and *M. genitalium* (*Mge*; Mollicutes), generated with PROMALS3D. The position numbering corresponds to *B. subtilis* MraZ. Consensus secondary structure (SS) predicted using PROMALS3D is shown (h, α-helix; e, β-strand). Dis, disorder (purple boxes) predicted by IUPred (Short) using Jalview. Highly conserved residues and the DXXXR motifs are highlighted. Disruption of the residues marked blue abolish oligomerization in *M. genitalium*^8^. Red arrows indicate the positions of the suppressor mutations.

It is established that MraZ recognizes specific repetitive sequences located within the transcriptional regulatory region of the *dcw* cluster referenced as the MraZ binding repeats (MBR)^2,3,5,8^. Structural analyses uncovered that MraZ forms a multimeric complex made of 8-12 subunits^6,8,9^ and contains two signature DXXXR DNA-binding motifs (**Fig. 1I**)^6,10^ and the importance of which have been experimentally validated^2,5^. Additionally, the possible ways by which these motifs may engage DNA have been proposed^2,3,10,11^. Nonetheless, how such a large atypical transcriptional regulatory complex binds DNA to cause repression has been puzzling. Excitingly, a recent study provided valuable new insights into MraZ-DNA interaction by solving the complex structure using cryo-electron microscopy (cryo-EM) using *Mycoplasma genitalium* MraZ^8^. It was proposed that the octameric MraZ closed donut-like complex must relax, such as through the opening of its ring, to engage all MBR. However, it is to be noted that all structural and biochemical studies were performed with purified MraZ in vitro in the absence of any additional factors that may influence MraZ oligomerization or transition between closed and open forms. Thus, despite these remarkable advances, the molecular basis by which MraZ functions under physiological condition remains unresolved.

In this study, we aimed to further our understanding of MraZ using two independent unbiased and targeted genetic approaches in *Bacillus subtilis* as well as by solving its crystal structure. For the unbiased investigation, we capitalized on the lethal phenotype we reported previously^5^, where we observed that overexpression of *mraZ* is toxic in *B. subtilis* due to disruption of cell division. Therefore, we posited that spontaneous suppressor mutations that allow cells to bypass MraZ-mediated cell death would shed light on features that are critical for this transcriptional regulation. Through this screen, we mapped four missense mutations within *mraZ* that impair the transcriptional repressor function of MraZ.

For the targeted approach, we focused on the C-terminal residues of MraZ. Notably, the distal C-terminal tip of MraZ is predicted to be disordered (**Fig. 2A**). Nevertheless, it has been demonstrated that the C-terminal stretch of structured amino acids play a crucial role in multimerization^6,8^. Intriguingly, the disordered C-terminus of MazE, a protein similar to MraZ^2^, was shown to be crucial for stronger DNA binding involving its partner protein (MazF)^12,13^. Similarly, the disordered C-terminus of another MraZ-like transcription factor AbrB, was found to be integral for its function owing to its importance in tetramerization^14–16^. These observations point to a potential regulatory role for the C-terminal residues. To test this possibility, we systematically truncated 1, 3, 6, or 12 amino acids and monitored the impact on the repressor function of MraZ. Our results show that the removal of 6 or more residues from the C-terminus of MraZ significantly diminishes its ability to bind DNA, consistent with a recent report^8^. In striking contrast, we find that the deletion of 1 or 3 residues converts MraZ into a stronger repressor. This underscores the critical regulatory role played by the unstructured C-terminal residues in modulating the function of MraZ.

**Figure 2.**
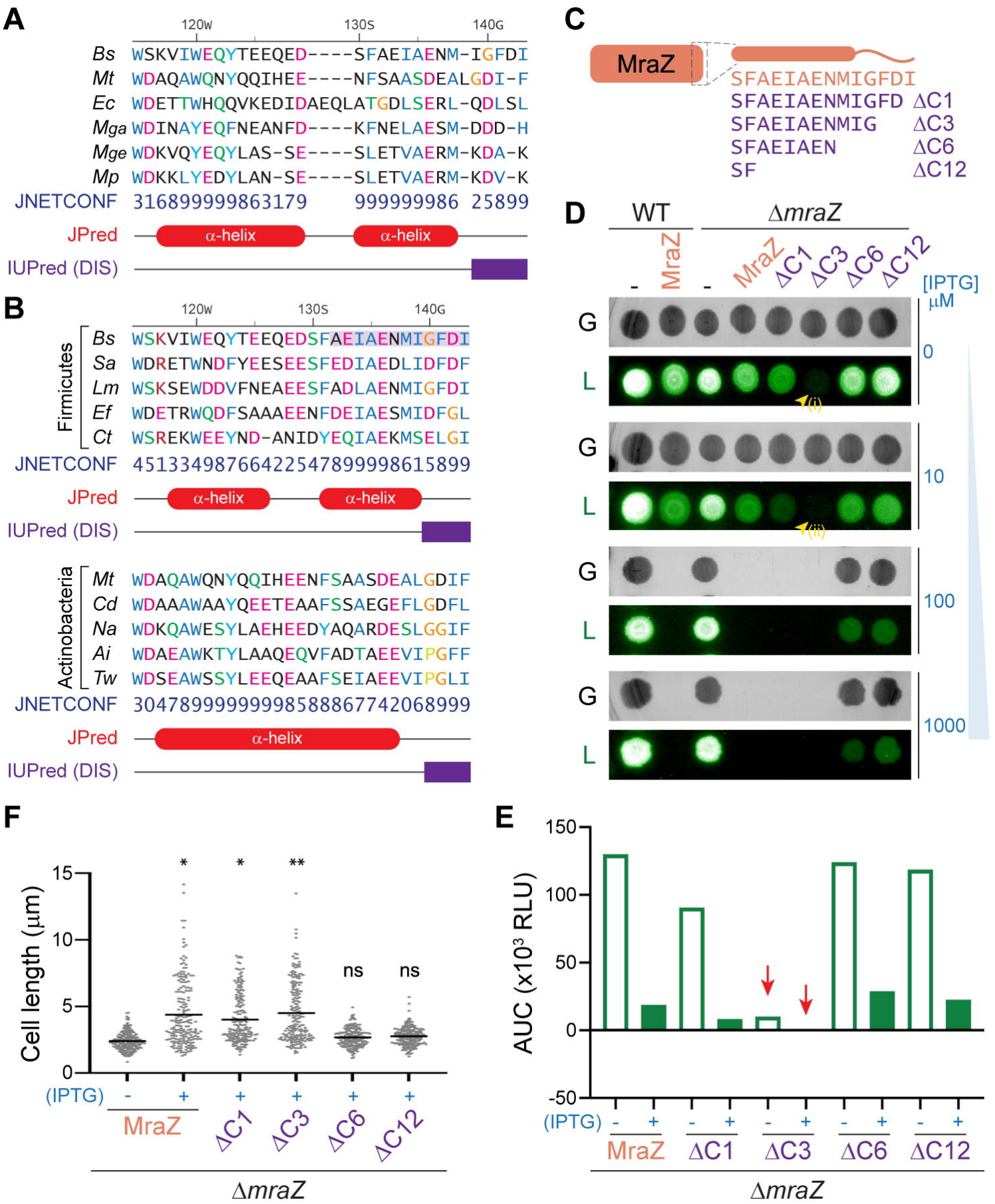
C-terminal disordered residues of MraZ fine-tune the repressor function. **(A, B)** Alignment of the C-terminal region sequences of MraZ from (A) *B. subtilis* (*Bs*), *M. tuberculosis* (*Mtb*), *E. coli* (*Ec*), *Mycoplasma gallisepticum* (*Mga*), *M. genitalium* (*Mge*), and *M. pneumoniae* (*Mpn*); and (B) Firmicutes: *Bs*, *S. aureus* (*Sa*), *Listeria monocytogenes* (*Lm*), *Enterococcus faecium* (*Ef*), and *Clostridium tetani* (*Ct*); and Actinobacteria: *Mtb*, *Corynebacterium diphtheriae* (*Cd*), *Nocardia asteroids* (*Na*), *Actinomyces israelii* (*Ai*), and *Tropheryma whipplei* (*Tw*). Sequences were aligned using T-Coffee program in Jalview. The residues are colored by physicochemical class using the Clustal2 color scheme: hydrophobic (blue), basic (red), acidic (magenta), polar uncharged (green), cysteine (pink), glycine (orange), proline (yellow), and aromatic/polar (cyan). Black residues do not meet the conservation threshold for any class. JPred based secondary structure prediction results and confidence score (JNETCONF) are provided. Disorder (DIS) region based on IUPred (short) prediction are shown as purple rectangles. **(C)** Schematic of C-terminal truncations generated in this study. MraZ mutants harboring stepwise deletion of C-terminal 1, 3, 6, or 12 (these 12 residues are highlighted in panel B) are labeled as ΔC1, ΔC3, ΔC6, and ΔC12. **(D)** Growth (G) and luminescence (L) of *P_mra_-lux* reporter strains in the WT background without (fKR73; -) or with inducible *mraZ* (fKR74; MraZ), and in the Δ*mraZ* background without (fKR78; -) or with an inducible copy of full-length *mraZ* (fKR217; MraZ), ΔC1 (fKR218), ΔC3 (fKR219), ΔC6 (fKR220), or ΔC12 (fKR221) grown in the presence of IPTG at indicated concentrations. Images are representative of three independent experiments. **(E)** AUC of RLU over 3 h for the strains in (D) grown without (-) and with (+) 1000 µM IPTG. Representative graphs of three biological replicates are shown. Red arrows point to marked decrease in *P_mra_-lux* activity seen in ΔC3 compared to MraZ control. **(F)** Cell length of Δ*mraZ* strains listed under (E) grown with (+) 1000 µM IPTG, compared with uninduced (-) Δ*mraZ* P_IPTG_-*mraZ* (fKR217). Each dot is one cell (n = 100) from one representative of three independent experiments; horizontal lines indicate the mean. Statistical analysis was performed on the means of the three independent experiments by one-way ANOVA with Dunnett’s post hoc test versus uninduced Δ*mraZ* P_IPTG_-*mraZ*: *, *P* < 0.05; **, P < 0.01; ns, not significant.

Additionally, we solved the crystal structure of the *B. subtilis* MraZ to elucidate the significance of these specific residues identified in our investigation. Our results suggest that they are likely involved in DNA recognition, subunit interactions and core packing. Taken together, this report identifies multiple key amino acids and features that may contribute to MraZ-DNA interaction and/or multimerization. The broad conservation of MraZ across bacteria suggests that the roles of the key residues identified here are potentially preserved in other organisms as well.

## Results

### Residues R15, C39, R70, and W120 are critical for MraZ function

We previously reported that uncoupling *mraZ* expression from MraZ autoregulation is toxic in *B. subtilis*^5^. In this case, elevated levels of MraZ shuts off the *mra* operon promoter (*P_mra_*; **Fig. 1A**). Moreover, we observed that this leads to depletion of essential cell division genes *ftsL* and *pbpB*, which in turn leads to cell division inhibition, which in *B. subtilis* manifests as filamentation. Lack of critical cell division proteins ultimately results in cell lysis which on solid growth medium is apparent due to the absence of colony formation. We harnessed this knowledge to isolate spontaneous suppressor mutants that circumvent the toxicity associated with excess MraZ. As demonstrated in our prior studies^17,18^, we speculated that characterization of such bypass mutants would shed light on the residues critical for the function of MraZ and/or other relevant biological pathways.

For this purpose, we engineered a transcriptional reporter of *mra* promoter using bacterial luciferase (*lux*)^19^. Through this, the luminescence signal from *P_mra_-lux* in otherwise wild type (WT) cells can be readily monitored (**Fig. 1B**). Importantly, the short half-life of luciferase (∼4 min)^20^ is ideal for our purpose of studying transcription repression compared to other reporter systems. Next, to test the responsiveness of our reporter, we introduced it in a strain containing an IPTG-dependent inducible copy *mraZ*. As shown in **Fig. 1B**, induction of *mraZ* leads to decreased luminescence suggesting MraZ is able to repress this promoter as expected.

Furthermore, we also confirmed that this repression is based on MraZ by introducing mutations in MBR (MBR*) as reported previously^5^. Again, as anticipated, MraZ dependent repression was absent in MBR* reporter (**Fig. 1CD**). Repression of *P_mra_-lux* (MBR) in response to *mraZ* overexpression and lack of repression in the case of *P_mra_-lux* (MBR*) are also apparent in agar plates containing increasing concentration of IPTG (**Fig. 1E**). Notably, as indicated in an earlier publication^5^, *mraZ* overexpression-dependent toxicity is also apparent at an IPTG concentration of 100 µM. Additionally, the rise of spontaneous suppressors is also evident (**Fig. 1E**, see red arrowhead (i)). As illustrated in **Fig. 1F**, regardless of whether the reporters (MBR vs. MBR*) are repressed or not, toxicity of excess MraZ stems from the inhibition of transcription from the native promoter.

Through isolation and characterization of multiple spontaneous suppressor mutants that grow in the presence of IPTG, we identified four unique missense mutations within *mraZ* that introduced R15C, C39G, R70H, or W120L substitutions. We next investigated the *P_mra_-lux* (MBR) activity in response to overexpression of mutant *mraZ*, in the absence of native *mraZ* (**Fig. 1G**). We find that R15C substitution completely abolishes the repressor function of MraZ consistent with the established role for this residue in DNA binding as part of the first DXXXR motif (**Fig. 1I**)^5^. In contrast, the C39G mutant puzzlingly retains its repressor activity comparable to that of unmutated MraZ. Despite this, on plate, we do not observe severe toxicity despite minimal promoter activity (**Fig. 1H**, see red arrowhead (ii)). R70H and W120L mutants display intermediate level of repression that does not result in lethality upon overproduction. Notably R15, C39 and R70 are well conserved among homologs, and W120 position is typically filled by an aromatic amino acid (**Fig. 1I**, see red arrows). Through this suppressor screen, we have identified C39, R70, and W120 as residues individually critical for supporting the repressor function of MraZ.

### C-terminal disordered residues fine-tune MraZ activity

We note that MraZ is predicted to harbor a highly disordered C-terminus (**Fig. 1I** and **2A**), and this feature is highly conserved among Gram-positive organisms of Firmicutes and Actinobacteria phyla (**Fig. 2B**). To investigate the importance of this region, we generated an IPTG-inducible mutant versions containing stepwise truncations of 1 (ΔC1), 3 (ΔC3), 6 (ΔC6), and 12 (ΔC12) residues from the C-terminus of *B. subtilis* MraZ (**Fig. 2C**). To prevent heteromeric complex formations, we deleted the native *mraZ* gene. We also introduced *P_mra_-lux* reporter to monitor the repressor function of MraZ. As shown in **Fig. 2D**, and consistent with what we observed before, overexpression of *mraZ* is toxic at higher IPTG concentrations (100 and 1000 µM IPTG). Similarly, overproduction of ΔC1 or ΔC3 is also toxic at this range. Curiously, we note moderate and severe decrease in *P_mra_-lux* promoter activity for ΔC1 and ΔC3, respectively, at 0 and 10 µM IPTG concentrations (**Fig. 2D**, see yellow arrowheads (i) and (ii)). This suggests that the C-terminal amino acids may hinder the assembly of DNA binding-competent MraZ complex. Thus, truncation of these amino acids allows for increased repressor function even in the absence of overexpression. In contrast, this was not the case with ΔC6 or ΔC12. Specifically, based on our results, the truncation of the C-terminal 6 or 12 residues significantly weakens, but not abolish, the DNA binding ability of MraZ. As a result, we do not observe toxicity for these mutants even at the highest IPTG concentration. Our liquid culture assay results further reinforce this inference (**Fig. 2E**). In a previous publication^5^, we showed that MraZ overproduction leads to cell division inhibition (filamentation) in a manner dependent on its DNA binding ability. Therefore, we imaged and quantified the cell lengths of MraZ truncation mutants. As shown in **Fig. 2F**, we observe increased cell length upon overproduction of MraZ, ΔC1, or ΔC3, but not ΔC6 or ΔC12. This data independently validates the repressor function of C-terminal deletion mutants. Collectively, our results reveal that the C-terminal disordered residues modulate the DNA binding activity of MraZ.

### Crystallographic analysis reveals that *B. subtilis* MraZ forms an octamer

To further elucidate the importance of the residues identified in this study, we sought the solve the structure of *B. subtilis* MraZ via X-ray crystallography. It is likely that the disordered C-terminal residues prevented crystallization of the full-length 143-residue protein based on our failed attempts. However, viable protein crystals formed readily with the deletion of the C-terminal 12 amino acids. Thus, the residues 132 to 143, indicated in **Fig. 2B**, are absent by design. Through this approach, the crystal structure of MraZ was determined at 2.83 Å resolution in space group P4_1_22, with eight protein chains in the asymmetric unit (PDB 40UU; **Table 1**). The crystal structure of *B. subtilis* MraZ octamer, shown in **Fig. 3A**, is similar to MraZ homologs of Gram-negative bacteria^6,8^.

**Figure 3.**
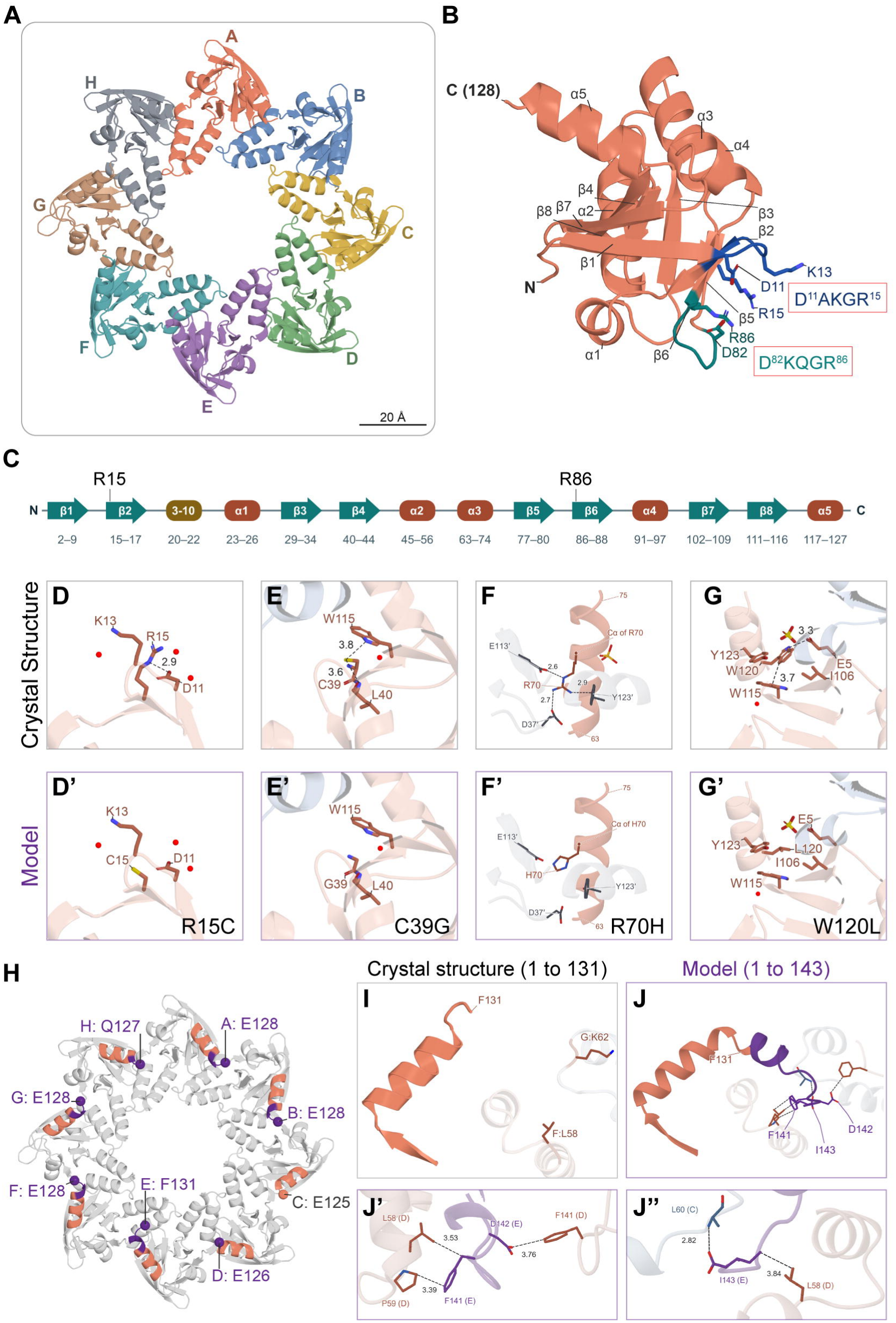
Crystal structure of *B. subtilis* MraZ and structure-based interpretation of the critical residues identified in this study. (**A**) Eight subunits of MraZ (1-131) octamer (PDB 40UU), shown in unique colors, form a closed ring with pseudo 8-fold symmetry, viewed along the ring axis. The scale bar represents 20 Å. (**B-C**) Secondary structure elements of chain A. N and C mark the first and last residues resolved in this chain (M1 and E128). (B) The two DXXXR motifs are colored separately, residues 11 to 15 (DAKGR) and 82 to 86 (DKQGR), with D11, K13, R15, D82 and R86 as sticks. (C) Teal arrows indicate β-strands (β1–β8), orange bars indicate α-helices (α1–α5), and the gold bar marks the short 3_10_ helix. Residue ranges are shown below each element. R15 and R86, the conserved arginine of the two DXXXR motifs, are indicated above. (**D-G**) All top panels show the crystal structure data of residues identified to be important for MraZ function in this report. D, E, F and G show R15, C39, R70 and W120, respectively. The bottom panels (D’-G’) show the same coordinates in the same orientation with the side chain of indicated mutated residue replaced in place. No other atom was moved and no refinement was carried out, so the two panels of a pair differ by the substitution alone. Labeled residues are drawn as sticks and a prime marks a residue of the neighboring protomer. Dashed lines and numbers in D-G are interatomic distances in Å, measured by atom name from the deposited coordinates for the chain shown. The two C39 contacts and the W120 to W115 contact are close approaches rather than hydrogen bonds. Ordered water molecules and sulfate ions within 4 and 6 Å of the labeled residues, respectively, are shown. The replaced side chains are modeled, so distance measurements are shown only in the upper panels (D-G). Cartoons are clipped 14 Å in front of and behind the labelled residues. (**H**) The positions of the eight C termini, viewed as in A. Residues 117 to 125 and 126 to 131 are colored separately, and a sphere marks the Cα atom of the last resolved residue of each chain. (**I-J**) The C-terminal helix of chain E (crystal structure; I) and the full-length octamer modeled using AlphaFold 3 and refined with coordinate-restrained Rosetta FastRelax (J). Residues 117 to 124 belong to helix α5 in all eight crystal chains. In chain E, α5 extends to E125 and residues 126-128 form a 3_10_ helix. (J) Shown in purple are modeled residues 132 to 143, which were deleted in our construct by design. These C-terminal residues were modeled in all eight subunits and one predicted orientation in chain E is shown. (J’) Modeled F141 makes carbon-carbon packing contacts with L58 (3.53 Å) and P59 (3.39 Å) of adjacent chain D. The D142 carboxylate in chain E lies 3.76 Å from the aromatic ring of F141 in chain D. (J’’) The I143 side chain in chain E packs against L58 in chain D (3.84 Å). Its terminal carboxylate oxygen lies 2.82 Å from the backbone nitrogen of L60 in chain C, consistent with a possible hydrogen bond in the model.

**Table 1.** Data collection and refinement statistics. Values in parentheses are for the highest-resolution shell. Rfree was calculated from 5.0% of reflections excluded from refinement throughout.

|  | **Native** |
|---|---|
| PDB ID | 40UU |
| Beamline | ALS 5.0.1 |
| Detector | DECTRIS PILATUS3 2M |
| Wavelength (Å) | 0.97741 |
| Temperature (K) | 100 |
| Space group | P4<sub>1</sub>22 |
| Cell dimensions a, b, c (Å) | 98.246, 98.246, 312.152 |
| α, β, γ (°) | 90, 90, 90 |
| Resolution (Å) | 78.04–2.83 (2.96–2.83) |
| Total reflections | 596,828 |
| Unique reflections | 37,584 |
| Completeness (%) | 100.0 (100.0) |
| Multiplicity | 15.8 (16.4) |
| Mean I/sigma(I) | 11.2 (0.9) |
| Rmerge | 0.225 (2.358) |
| Rmeas | 0.232 (2.433) |
| Rpim | 0.058 (0.595) |
| CC1/2 | 0.997 (0.570) |
| Refinement resolution (Å) | 78.04–2.83 |
| No. reflections (work / free) | 35,717 / 1,866 |
| Rwork / Rfree | 0.232 / 0.264 |
| No. atoms (protein / sulfate / water) | 8,198 / 80 / 96 |
| Mean B-factor, overall (Å<sup>2</sup>) | 75.8 |
| Mean B, protein / sulfate / water (Å<sup>2</sup>) | 75.9 / 88.7 / 52.9 |
| R.m.s.d. bond lengths (Å) | 0.003 |
| R.m.s.d. bond angles (°) | 1.02 |
| Ramachandran favoured / allowed / outliers (%) | 96.9 / 2.1 / 1.0 |
| Rotamer outliers (%) | 2.1 |
| Clashscore | 4.6 |
| MolProbity score | 1.67 |
| Molecules in asymmetric unit | 8 |

The eight protomers assemble into a closed octameric ring with non-crystallographic, pseudo 8-fold symmetry (**Fig. 3A**). Consecutive subunits are related by rotations of 43.6 to 47.3° about a common axis, mean 45.1°, and superpose on one another within 0.13 to 0.43 Å over their Cα atoms. The ring measures approximately 113 Å in outer diameter and 46 Å in height between the extreme non-hydrogen atoms along the ring axis. The central channel is approximately 31 Å across at its narrowest. Individual protomers span 36 to 45 Å along that axis, the axial figure being more sensitive than the diameter to how far each C-terminal tail is resolved. On a Cα basis the same ring measures 110, 40 and 33 Å, which is similar to the MraZ octamer structures of *Mycoplasma pneumoniae* and *M. genitalium*^6,8^.

Individual protomers are comprised of eight β-strands and five α-helices (**Fig. 3BC**). The strand assignment is unambiguous in seven of the eight chains. In the eighth (chain G), two of the strands (β2 and β6) are modeled throughout but are not assigned by the same criterion. The antiparallel β-sheet cradle is flanked by external α-helices. Full-length MraZ homolog structures (e.g., 1N0E and 9QLG) carry an additional C-terminal α-helix beginning near native residue 129, present in 56 of 57 chains across the five deposited full-length entries, which our ΔC12 construct is unable to resolve.

Consistent with previous structural investigations of MraZ^6,8^ and other MraZ-like proteins (AbrB/MazE)^21^, we find that each protomer adopts the swapped-hairpin β-barrel fold built from two tandem, homologous UPF0040 family sequences that together form a single folding domain. Thus, a single MraZ protomer is the structural equivalent of two swapped-hairpin units fused into one chain^10^. This positions the two DXXXR motifs (**Fig. 1I**) proximal to each other. In the present structure the two motifs span the β1-β2 (D^11^-X-X-X-R^15^) and β5-β6 (D^82^-X-X-X-R^86^) turns and extend into β2 and β6, respectively (**Fig. 3BC**). Notably, disruption of either R15 or R86 abolishes MraZ-DNA interaction^5^. Thus, this unique arrangement of the two DXXXR motifs is critical for the function of MraZ. The highly-conserved DNA-recognition residues K13, R15 and R86 (**Fig. 1I**) map to the outer surface of the ring, with their guanidinium and amine tips at radii of approximately 50 to 56 Å from the ring axis where they are modelled (**Fig. 3B**). Several of these side chains are truncated at the last atom supported by density. This disposition was already evident in the first MraZ structure in *M. pneumoniae*, in which the DXXXR motifs form the tip of a protrusion on a positively charged outer rim, set against a negatively charged inner surface^6^. This topology is consistent with prior predictions^10^ and experimental observations^8^.

### Structural analysis reveals the significance of the residues identified in this study to be critical for MraZ function

To analyze the importance of the residues identified in our suppressor screen (**Fig. 1GH**) with the help of crystal structure data, each amino acid substitution was modeled on the deposited coordinates by replacing the side chain in place, leaving other atoms unchanged. Contacts at the four substitution areas were measured in the deposited structure, by atom name, across all eight protomers. As the substituted side chains are modeled, contact distance was not measured for them. In general, the variants fall into three groups: (i) the DNA-binding cradle and its supporting strand; (ii) the oligomerization interface; and (iii) the hydrophobic core.

R15: The arginine at position 15 is part of the first DXXXR (D^11^-A-K-G-R^15^) motif (**Fig. 3B**) and is one of the basic residues required for protein-DNA interaction. From the crystal structure we can infer that the guanidinium NE atom of R15 forms a hydrogen bond with the D11 carboxylate OD2 at 2.84 to 2.86 Å in all eight protomers (**Fig. 3D**). R15C substitution removes that side chain and, with it, the corresponding major-groove contact observed in DNA-bound *M. genitalium* MraZ^8^ (**Fig. 3D’**). D11 itself remains satisfied, since it also accepts hydrogen bonds from the A12, K13 and G14 backbone amides and from R86 where its guanidinium group is resolved. Thus, DNA binding is expected to be impaired in R15C variant, consistent with the loss of chromosome localization reported for R15A^5^.

C39: This cysteine lies in the β3-β4 hairpin that scaffolds the DNA binding cradle. Its thiol sulfur sits 3.58 Å from the L40 backbone nitrogen and 3.81 Å from the W115 indole nitrogen in all eight protomers (**Fig. 3E**). Both distances are long for hydrogen bonds and are better described as close polar contacts. C39G mutation removes the thiol and is predicted to increase local loop flexibility while leaving DNA recognition largely intact (**Fig. 3E’**).

R70: As shown in **Fig. 3F**, this arginine is a three-point anchor at the subunit interface. Each of the three guanidinium nitrogens are within the hydrogen bonding distance between a different residue of the neighboring subunit, in all eight interfaces: NH2 to D37 OD2 at 2.53 to 2.79 Å, NE to E113 OE1 at 2.63 to 2.75 Å, and NH1 to Y123 OH at 2.80 to 3.02 Å. Histidine substitution at this position is predicted to disrupt this three-contact network (**Fig. 3F’**), as it cannot reproduce a three-point arrangement from a single imidazole, so assembly is predicted to be weakened, and because histidine has a side-chain pKₐ of ∼6 the residual interaction is expected to be pH-dependent. However, the modeled substitution leaves the DNA-binding cradle intact. Thus, the reduced repressor function observed for the R70H MraZ mutant (**Fig. 1GH**), could be attributed to weakened inter-subunit interaction.

W120: The tryptophan residue at position 120 clamps the C-terminal helix against the N-terminal region (**Fig. 3G**). Its indole nitrogen lies 3.33 Å from the E5 carboxylate in all eight protomers, and the indole stacks against W115 and packs against I106 and Y123. W120L substitution removes the indole and is predicted to leave a cavity in the hydrophobic core (**Fig. 3G’**). Therefore, the local intramolecular stability, and consequently, multimerization are predicted to be negatively affected. This may underlie the weakened DNA binding activity exhibited by this mutant (**Fig. 1GH**).

C-terminal disordered residues: As crystallization was feasible only upon truncation of the C-terminal 12 residues (MraZ 1 to 131; instead of 1 to 143), the experimental structure data for these residues remains elusive. Curiously, however, the precise position of residues between 125 and 131 were hard to assign and varied among eight protomers (**Fig. 3H**). In chain E, helix α5 extends through E125, followed by a short 3_10_ helix through E128 and the following three residues form a tail ending at F131 (**Fig. 3I**). Modeling the full-length octamer predicts an α-helix between F131 and E136, while the subsequent seven amino acids remain unstructured (**Fig. 3J**). The original AF3 mean Cα pLDDT was 86.2 for residues 132–136 and 62.7 for residues 139–143, so the contacts at the tip are tentative. Thus, the inverse relationship we observe between ΔC3 and ΔC6, with the former strengthening and the latter weakening the repressor function (**Fig. 2DE**), is unclear. Further experiments are therefore needed to identify the underlying mechanism behind this intriguing observation.

## Discussion

MraZ is a highly conserved transcriptional regulator of cell division and cell wall synthesis in multiple bacterial phyla, yet how it assembles into an octameric or a larger complex and engages DNA was unclear. This specific question was addressed by a recent cryo-EM study via solving the structure of DNA-bound MraZ complex^8^. Here, it was proposed that the octameric ring must undergo structural transition to engage all MraZ binding repeat sequences. The intrinsic features or extrinsic factors that facilitate this transition remains to be validated. However, it was speculated that DNA recognition may promote multimerization or octamer-ring relaxation, owing to the proximity of tandem MraZ binding repeats. This cooperative binding modality may in turn dictate the strength of transcriptional response.

Although MraZ-DNA interaction is now relatively well understood, fundamental differences remain unexplained. MraZ serves as a transcriptional repressor in *B. subtilis*^5^, *Corynebacterium glutamicum*^22^, and *Escherichia coli*^2^. In contrast, MraZ is an activator of *dcw* gene expression in *Mycoplasma* and *Neisseria* species^3,23^.

Nonetheless, all previous structural studies have focused exclusively on Gram-negative bacteria, with most insights derived from *Mycoplasma* species in which MraZ is a transcriptional activator^6,8,9^. Thus, the mechanistic basis behind how the same protein either blocks transcription or enhances it requires further clarification.

In this report, we aimed to further enhance our understanding of MraZ in the Gram-positive model bacterium *B. subtilis*. Through a suppressor screen, we identified specific key residues that are important for MraZ activity. Using this unbiased approach, we discovered that C39, R70 and W120 residues are required for optimal DNA binding. Curiously, we observed that C39G mutant retains its repressor function at near-WT level in liquid culture (**Fig. 1G**). However, unlike WT, it was not lethal upon overproduction on solid growth medium (**Fig. 1H**). On the other hand, mutation of R70 and W120 resulted in moderate and substantial reduction in repressor function, respectively (**Fig. 1G**). Accordingly, overproduction of either mutant was not toxic to cells (**Fig. 1H**). Additionally, our results re-confirmed the importance of the R15 residue^5^. Among these key residues, W120 appears to vary most among the aligned species, although this site is often occupied by an aromatic residue. With the aid of crystal structure, we deduced the physiological relevance of these residues to DNA recognition (R15)^5^, scaffolding of DNA-binding cradle (C39), subunit-subunit interaction (R70), and hydrophobic core stabilization (W120).

In *M. genitalium* MraZ, deletion of the C-terminal α-helix and alanine substitutions of two less-conserved phenylalanine residues which are critical for inter-subunit interactions (**Fig. 1I**, see highlighted region), ablated oligomerization, which drastically reduced the ability of the mutant protein to bind DNA^8^. In *B. subtilis* MraZ, we found that deletion of the C-terminal 12 amino acids favored MraZ crystallization and the crystal structure revealed that the ΔC12 construct formed a closed octamer in the crystal. Therefore, in this study, we explored the role of these highly-conserved but unstructured C-terminal residues. Through a systematic analysis, we discovered that the disordered amino acids located at the C-terminus of MraZ play a crucial regulatory role. Our data revealed that the deletion of C-terminal 3 amino acids significantly enhanced the repressor function (**Fig. 2DE**). Specifically, we noticed robust repression even at low inducer concentrations, which suggests that truncation of the C-terminal 3 residues favors oligomerization and/or circumvents some form of cellular signal that restricts MraZ assembly. In fact, deletion of just 1 amino acid from the C-terminus leads to enhanced repressor function, albeit not to the same extent as the ΔC3 mutant. However, deletion of the C-terminal 6 or 12 residues significantly weakened the repression function of MraZ. These observations suggest that the disordered residues of MraZ play a crucial regulatory role in *B. subtilis* and likely also in other organisms. In summary, our data demonstrates that MraZ-mediated repression is not a simple ON/OFF switch, rather it acts a tunable system amenable to evolutionary calibration via as little as a single amino acid change. In addition, it contains intrinsic regulatory features, such as the C-terminal disordered residues, to self-restrain MraZ activity based on protein level, due to autoregulation, and/or other intracellular signals.

## Materials and Methods

### Growth conditions and strain construction

All *B. subtilis* strains are derivatives of PY79^24,25^. *B. subtilis* and *E. coli* (DH5α for cloning) strains were grown in lysogeny broth (LB) or on LB agar at 37 °C unless otherwise indicated. Antibiotics were used at the following final concentrations: kanamycin, 50 µg/mL for *E. coli* and 10 µg/mL for *B. subtilis*; spectinomycin, 100 µg/mL; chloramphenicol, 5 µg/mL; and ampicillin, 100 µg/mL. IPTG (isopropyl β-D-1-thiogalactopyranoside) was used at 1 mM or as indicated. Plasmids were constructed by traditional cloning method or Gibson Assembly as described in the supplemental methods, propagated in *E. coli* DH5α, and verified by Sanger sequencing (Genewiz). *mraZ* knockout strain was received from the Bacillus Genetic Stock Center^26^. Strains and oligonucleotides used in this study are listed in **Tables S1** and **S2**.

### Suppressor screen

MW189 (*P_IPTG_-mraZ*)^5^ was plated on LB agar containing 1 mM IPTG, and colonies that grew were re-streaked on 1 mM IPTG to confirm cell survival. To separate suppressors in the inducible copy from those elsewhere in the genome, the inducible *mraZ* construct at *amyE* was replaced with a chloramphenicol resistance cassette by transforming with KR618 (*amyE::cat*; a kind gift from Dr. Kumaran Ramamurthi) chromosomal DNA. These strains were then transformed with pMW35^5^ to reintroduce a fresh inducible copy of *mraZ* and screened for lethality on LB agar with 1 mM IPTG. If the resulting strain exhibited toxicity in the presence of IPTG, then the original strain was carried forward as potentially harboring intragenic suppressor mutations in the inducible *mraZ* copy at the *amyE* locus. To exclude mutations in *lacI*, strains were transformed with PE549 chromosomal DNA to introduce a *lacI* reporter (*P_IPTG_-lacZ*; kindly provided by Dr. Jennifer Herman)^27^ at *sacA* locus and plated on LB agar containing 40 µg/mL X-gal and 1 mM IPTG. Blue colonies indicated normal LacI function, and these strains were presumed to carry intragenic suppressors. The inducible *mraZ* allele from each initial suppressor was amplified from chromosomal DNA with oP209/oP210 and Sanger sequenced (Genewiz) to identify the nature of mutation. For monitoring the *P_mra_* promoter activity, the chromosomal DNA from suppressor strains SS44, SS49, SS10, and SS39 were transformed into fKR78 to create fKR224, fKR225, fKR227, and fKR223.

### Luminescence assay

Strains were grown in 2 mL LB at 37 °C to OD_600_ ∼1.0, back-diluted to OD_600_ 0.1 in 2 mL, and grown at 37 °C for 45 minutes. Cultures were split, and IPTG was added to one half at 1 mM. For each condition, 100 µL was dispensed into three wells (technical replicates) of a black, clear-bottom 96-well plate (Costar) covered with a lid. Luminescence and OD_600_ were measured every 10 minutes for 10 hours in a BioTek Synergy H1 plate reader at 37 °C with continuous shaking. Area under the curve (AUC) was calculated from raw RLU over a 3-hour window post-induction. Data presented represent at least three biological replicates, each averaged from three technical replicates. Differences between strains and IPTG conditions were assessed by two-way ANOVA with Tukey’s post hoc test. Percent repression was calculated as 1 − (AUC with IPTG / AUC without IPTG) and compared across strains by one-way ANOVA with Tukey’s post hoc test using un-normalized values; values are presented normalized to the reference strain indicated (100%). Analyses were performed in GraphPad Prism, and *P* < 0.05 was considered significant.

### Spot assays

Strains were grown at 37 °C in 2 mL LB to OD_600_ ∼1.0, back-diluted to OD_600_ 0.1 in 2 mL, and grown for two hours. A 2 µL aliquot of each culture was spotted onto LB agar with or without 1 mM IPTG or as indicated. Plates were incubated at 37 °C for 16 hours. Plates were imaged using BioRAD Chemidoc Imaging System on colorimetric auto-optimal setting and chemi-luminescence with manual 200s exposure. All assays were performed with at least three independent biological replicates; representative images are shown.

### Fluorescence microscopy

Strains were grown at 37 °C in 2 mL LB to OD_600_ 1.0–1.2, back-diluted to OD_600_ 0.1 in 2 mL, and IPTG was added at 1 mM final concentration or as indicated. Cells were grown for 2 hours after induction. Sample preparation and imaging were performed as described previously^28^. Cell lengths were quantified using ImageJ.

### Bioinformatics analyses

Multiple sequence alignment and secondary structure features of MraZ homologs of organisms indicated were analyzed using Clustal Omega/T-Coffee^29^, PROMALS3D^30^, Jalview^31^, IUPred^32^, and JPred^33^.

### Protein purification

The C-terminal 12 residues of the 143-residue full-length protein were deleted to promote crystallization. The vector-derived N-terminal His₆-thrombin fusion followed by a Met-Ala-Ser cloning junction and MraZ (1 to 131) resulted in the expressed chain length of 154 residues. Thus, the encoded amino acid sequence MGSSHHHHHHSSGLVPRGSH-MAS-MraZ (1 to 131), had native Met1 at position 24 of the deposited SEQRES. The tag was not cleaved and is disordered in the maps. pMW76 was transformed into *E. coli* BL21(DE3) for overexpression. Cells were grown in LB with 50 µg/mL kanamycin at 37 °C to OD_600_ 0.6 to 0.8, induced with 0.25 mM IPTG, and expressed overnight at 20 °C. Cells were resuspended in 20 mM Tris-HCl pH 8.0, 300 mM NaCl, 10% (v/v) glycerol and 40 mM imidazole containing protease inhibitor, lysed by sonication, and clarified by centrifugation at 40,000 × g for 60 min at 4 °C. The His-tagged protein was captured on TALON cobalt-affinity resin and eluted with a linear gradient of the same buffer containing 1.5 M imidazole. Peak fractions were pooled and further purified by size-exclusion chromatography on a HiLoad 16/60 Superdex 75 column. The pooled protein was buffer-exchanged into 20 mM Tris-HCl pH 8.0 and 500 mM NaCl and concentrated to 10 to 15 mg/mL.

### Crystallization

Purified MraZ (1 to 131) at 10 mg/mL was mixed with a synthetic double-stranded DNA oligonucleotide (4 mM) in a 1:2 protein to DNA volume ratio. The DNA was derived from the *P_mra_* promoter, which carries three GTGG(A/T)G repeats recognized by MraZ binding with a 10-bp period (5′-AGTTGTGGAGCGAAGTGGTGAATAGTGGTGAGTT-3′)^5^. The duplex used corresponds to a single recognition box with a terminal AT overhang to promote end-to-end stacking of duplexes in the lattice (forward strand 5′-AGTGGTGATA-3′, reverse strand 5′-TCACCACTTA-3′). Crystals were grown by vapor diffusion at 293 K, mixing the complex with reservoir solution in a 1:1 ratio. Initial crystals were obtained from the Natrix HT screen (Hampton Research) in 0.2 M calcium chloride dihydrate, 0.05 M HEPES sodium pH 7.5, 28% (v/v) PEG 400 and 0.002 M spermine. Crystal quality was improved by supplementing this condition with 0.1 M ammonium sulfate (Additive Screen HT, Hampton Research), which is the source of the sulfate ions observed in the structure. Crystals were cryoprotected in reservoir solution supplemented with 15% (v/v) glycerol and flash-cooled in liquid nitrogen.

### Data collection and processing

Diffraction data were collected at 100 K on beamline 5.0.1 of the Advanced Light Source using a DECTRIS PILATUS3 2M detector at a wavelength of 0.97741 Å. A total of 440 images were recorded over a 220° sweep with 0.5° oscillation. Data were indexed, integrated and scaled with xia2/DIALS using the automated processing pipeline at the beamline, which set a 2.73 Å limit from a tanh fit to CC1/2 at a threshold of 0.3. The scaled unmerged observations were then re-merged with AIMLESS at a 2.83 Å limit and converted to amplitudes with CTRUNCATE, with the existing free-R flags imported rather than regenerated. The 2.83 Å limit is the highest-resolution shell in which CC1/2 exceeds 0.5. Diffraction is anisotropic: in the uncut data CC1/2 along the hk plane falls below 0.3 at 2.87 Å, while the l axis extends to 2.73 Å. Data-collection statistics are provided in **Table 1**.

### Structure solution and refinement

The structure was solved by molecular replacement with Phaser, using an AlphaFold model of the MraZ octamer as the search model. The model was rebuilt in Coot and refined with REFMAC5 in CCP4, using isotropic B-factors, local NCS restraints across the eight copies, and riding hydrogens. Ordered solvent was modelled into difference density and retained only where supported by 2mFₒ−DFᴄ density and hydrogen-bonding geometry. The refined coordinates contain 8 protein chains, 16 sulfate ions, and 96 water molecules. Asn and Gln side-chain amide orientations were optimized and side-chain rotamers were rebuilt against the density. Model geometry and fit were validated with MolProbity and with the wwPDB validation server. The clashscore, rotamer-outlier, Ramachandran and MolProbity-score values in **Table 1** are those reported for the deposited coordinates. Refinement statistics are shown in **Table 1**.

### Structural analysis

Interatomic distances at the point-substitution sites were measured in the deposited coordinates with atoms matched by name and chain, and are reported as the range over the eight protomers. Contacts between subunits are quoted for the pair of chains that carries them, established from the ring order rather than from chain lettering. Ring dimensions are given as extents over heavy atoms unless stated otherwise. Substitutions shown were modelled by replacing the side chain in place on the deposited coordinates, with no refinement and no other atom moved.

### Structural modeling

Crystal structure of the *B. subtilis* MraZ (1–131) octamer (2.83 Å, PDB 40UU) was the template for R15C, R23I, C39G, Q50R, R70H, and W120L. The four suppressor substitutions are shown in **Fig. 3D′–G′**. Each substitution was modeled independently by replacing the side chain at the indicated site while holding the backbone and all surrounding atoms fixed. We compared each model with the corresponding wild-type site in the same orientation to assess changes in local packing. For the contact distances at these sites, we measured the separation between the named atoms in the unmodified crystal structure across the eight protomers, using atoms from neighboring protomers for inter-subunit contacts. Full-length MraZ (1–143) was modeled as an octamer using AlphaFold 3^34^. The top-ranked AF3 octamer (model 0) was converted to PDB format with Gemmi 0.7.4^35^ and refined using Rosetta FastRelax (release 408, build 2025.37) using the REF2015 score function^36,37^. Each run comprised five FastRelax repeats with expanded sampling of the first two side-chain torsion angles. Throughout refinement, we applied positional restraints to backbone and side-chain heavy atoms in all eight chains, including the C-terminal tails, using the input coordinates as the reference^38^. Of the three completed models, we selected the one with the lowest total Rosetta score (−2900.183 Rosetta energy units) to examine the predicted tail conformation and its contacts with neighboring subunits. Distances in Fig. 3J′ and J″ were measured in this model. Segment pLDDT values were averaged over Cα atoms in all eight chains of the original AF3 model. For the computational Δ132–143 comparison, we removed residues 132–143 from each chain of the selected full-length model using Gemmi. We then generated one relaxed octamer with the same FastRelax protocol, restraining the retained atoms to their positions in the truncated input model.

## Acknowledgements

We are grateful to the members of the Eswara and Chen laboratories for their feedback. This work was supported by the National Institutes of Health (R35GM133617 to PJE; R01AI185760 to YC) and Center for Antimicrobial Resistance award from the University of South Florida (PJE). The funders had no role in study design, data collection and analysis, decision to publish, or preparation of the manuscript.

## Author Contributions

Study design (KR, HM, MBW, YC, PJE), strain construction and data acquisition (KR, HM, MW, KRH, AW, LS, AHN, MD, EL), data analysis (KR, HM, MBW, KRH,

AW, LS, AHN, MD, EL, YC, PJE), manuscript writing (KR, HM, YC, PJE), manuscript comments (MBW and EL), resources (YC, PJE), funding (YC, PJE), and supervision (YC, PJE).

## Declaration of interests

The authors declare no competing interests

## Data availability

The coordinates and structure factors for the *B. subtilis* MraZ (1-131) crystal structure have been deposited in the Protein Data Bank under accession code 40UU. The entry is on hold pending public release.

## Notes

### Competing Interest Statement

The authors have declared no competing interest.

