## Supplemental Tables S1 and S2 for "Genetic and structural analyses elucidate residues critical for the function of MraZ, a widely conserved bacterial transcriptional regulator"

[*]Corresponding authors: ychen1@usf.edu (YC) and eswara@usf.edu (PE)


#### SUPPLEMENTAL FIGURE AND TABLE LEGENDS

**Supplemental Table 1: Strains used in this study**

**Supplemental Table 2: Oligonucleotides used in this study**

### SUPPLEMENTAL METHODS

#### Plasmid Construction

*Escherichia coli* DH5α was used for cloning purposes.

#### Construction of MraZ C-terminal truncations

Truncations lacking the C-terminal 1, 3, 6, or 12 residues of MraZ (ΔC1, ΔC3, ΔC6, ΔC12) were amplified from *Bacillus subtilis* PY79 chromosomal DNA using oMW114 paired with oMW221, oMW220, oMW210, and oMW211, respectively. Amplicons and pDR111 (kind gift from Dr. David Rudner) were digested with HindIII and NheI and ligated to generate pLS3, pLS4, pLS5, and pMW67.

#### Luciferase-based promoter reporter construction

Reporter plasmids were constructed by Gibson Assembly (New England Biolabs). The wild-type $P_{mra}$ promoter was amplified from PY79 chromosomal DNA with oKR80/oKR81. The MBR* mutant promoter was amplified from gBlock gMW11[1] with the same primers. The backbone pBS3Klux[2] was linearized by PCR with oKR78/oKR79. Promoter fragments and linearized vector were assembled, transformed into DH5α, and sequence-verified, yielding pKR18 (WT) and pKRH38 (MBR*). These were transformed into PY79 to create fKR73 and fKR75. To overexpress *mraZ* in these reporter backgrounds, fKR73 and fKR75 were transformed with pMW35[1], creating fKR74 and fKR76. *mraZ* deletion was achieved by transforming the chromosomal DNA of BKE15130[3], received from the Bacillus Genetic Stock Center, into fKR73 to create fKR78. The truncation overexpression plasmids pLS3, pLS4, pLS5, and pMW67 were transformed into fKR78 to create fKR218, fKR219, fKR220, and fKR221, respectively.

#### *mraZ* overexpression plasmid

*mraZ* was amplified from PY79 chromosomal DNA with oMW226/oMW228. The amplicon and pET28a were digested with HindIII and NheI, ligated, transformed into DH5α. The sequence-verified resulting plasmid is pMW76.

### Table S1: Strains used in this study

*BKE strain is from Bacillus Genetic Stock Center

| Strain | Genotype | Reference |
| --- | --- | --- |
| PY79 | *B. subtilis (wild type)* | Youngman et al., 1984 |
| fKR73 | *sacA::*$P_{mra}$*-lux kanR* | pKRH18 → PY79 |
| fKR74 | *sacA::*$P_{mra}$*-lux kanR amyE::*$P_{hy\text{-}spank}$*-mraZ specR* | pMW35 → fKR73 |
| fKR75 | *sacA::*$P_{mra(MBR*)}$*-lux kanR* | pKRH38 → PY79 |
| fKR76 | *sacA::* $P_{mra(MBR*)}$*-lux kanR amyE::*$P_{hy\text{-}spank}$*-mraZ specR* | pMW35 → fKR73 |
| fKR78 | *sacA::*$P_{mra}$*-lux kanR ΔmraZ::erm* | BKE15130 → fKR73 |
| MW189 | *amyE::*$P_{hy\text{-}spank}$*-mraZ specR* | White et al., 2022 |
| SS10 | *amyE::*$_{Phy\text{-}spank}$*-mraZ(R70H) specR* | This study |
| SS39 | *amyE::*$P_{hy\text{-}spank}$*-mraZ(W120L) specR* | This study |
| SS44 | *amyE::*$P_{hy\text{-}spank}$*-mraZ(R15C) specR* | This study |
| SS49 | *amyE::*$P_{hy\text{-}spank}$*-mraZ(C39G) specR* | This study |
| fKR217 | *sacA::*$P_{mra}$*-lux kanR ΔmraZ::erm amyE::*$P_{hy\text{-}spank}$*-mraZ specR* | pMW35 → fKR78 |
| fKR218 | *sacA::*$P_{mra}$*-lux kanR ΔmraZ::erm amyE::*$P_{hy\text{-}spank}$*-mraZ (ΔC1) specR* | pLS3 → fKR78 |
| fKR219 | *sacA::*$P_{mra}$*-lux kanR ΔmraZ::erm amyE::*$P_{hy\text{-}spank}$*-mraZ (ΔC3) specR* | pLS4 → fKR78 |
| fKR220 | *sacA::*$P_{mra}$*-lux kanR ΔmraZ::erm amyE::*$P_{hy\text{-}spank}$*-mraZ (ΔC6) specR* | pLS5 → fKR78 |
| fKR221 | *sacA::*$P_{mra}$*-lux kanR ΔmraZ::erm amyE::*$P_{hy\text{-}spank}$*-mraZ (ΔC12) specR* | pMW67 → fKR78 |
| fKR223 | *sacA::*$P_{mra}$*-lux kanR ΔmraZ::erm amyE::*$P_{hy\text{-}spank}$*-mraZ(W120L) specR* | SS39 → fKR78 |
| fKR224 | *sacA::*$P_{mra}$*-lux kanR ΔmraZ::erm amyE::*$P_{hy\text{-}spank}$*-mraZ(R15C) specR* | SS44 → fKR78 |
| fKR225 | *sacA::*$P_{mra}$*-lux kanR ΔmraZ::erm amyE::*$P_{hy\text{-}spank}$*-mraZ(C39G) specR* | SS49 → fKR78 |
| fKR227 | *sacA::*$P_{mra}$*-lux kanR ΔmraZ::erm amyE::*$P_{hy\text{-}spank}$*-mraZ(R70H) specR* | SS10 → fKR78 |
| KR618 | *amyE::catR* | Kumaran Ramamurthi |
| PE549 | *sacA::*$P_{hy\text{-}spank}$*-lacZ ermR* | Jennifer Herman |

### Table S2: Oligonucleotides used in this study

| Primer # | Sequence (5’→3’) |
| --- | --- |
| oKR78 | GCTCTAGAAGCGGCCGCG |
| oKR79 | GTCCGGCAAAAAAGGGCAAG |
| oKR80 | ACTAGGACACCTTGCCCTTTTTTGCCGGACGATCTCTTGCCCCACTTTC |
| oKR81 | AACATGAGAATTCGCGGCCGCTTCTAGAGCCGCCAGATTCCGGAAGAG |
| oMW114 | AATGA AAGCTT ACATAAGGAGGAACTACT ATGTTTATGGGTGAATATCAGCATACC |
| oMW210 | AATGA GCTAGC TTAGTTTTCAGCAATTTCAGCAAATGAATC |
| oMW211 | AATGA GCTAGC TTAAAATGAATCTTCTTGCTCTTCTGTGTATT |
| oMW212 | AATGA AAGCTT ACATAAGGAGGAACTACTATGAGTAAAGGAGAAGAACTTTTCACTG |
| oMW213 | AATGA GCTAGC TCCGGAACCTTCAAGGCCAGAAC |
| oMW214 | AATGA GCTAGC ATGTTTATGGGTGAATATCAGCATACC |
| oMW220 | AATGA GCTAGC TTAC CCA ATC ATG TTT TCA |
| oMW221 | AATGA GCTAGC TTAATCAAACCCAATCATGTTT |
| oMW225 | AATGA GCTAGC TTAGTTTTCAGCAATTTCAGCAAATGAATCTTC |
| oMW226 | AATGA GCTAGC ATGTTTATGGGTGAATATCAGCATA |
| oMW228 | AATGA AAGCTT TTAAAATGAATCTTCTTGCTCTTCTGTGTATT |
| oP392 | AATGCGTCGACACATAAGGAGGAACTACTATGAGTAAAGGAGAAGAACTTTTC |
| oP393 | AATAA GCTAGC TTTGTATAGTTCATCCATGCC |
| oLS1 | AATGA GCTAGC TTAATCAAACCCAATCATGTTT |
| oLS2 | AATGA GCTAGC TTACCCAATCATGTTTTCA |
| oLS3 | AATGA GCTAGC TTAGTTTTCAGCAATTTCAGCAAATGAATCTTC |
| oLS4 | AATGA GCTAGC TTAAAATGAATCTTCTTGCTCTTCTGTGTATT |
